# Reelin regulates subtype-specific dendritic remodeling and connectivity of bipolar cells in the developing mouse retina

**DOI:** 10.64898/2026.12.08.772262

**Authors:** Rajashree Venkatraman, Marlon Fraga Mattos, Elizabeth Zuniga-Sanchez

## Abstract

The nervous system is comprised of multiple neuronal subtypes that exhibit distinct morphologies and patterns of synaptic connectivity. During development, distinct neuronal populations use different strategies to wire appropriately to their respective synaptic partners. However, the molecular mechanisms that govern subtype-specific wiring remain poorly understood. In the present study, we used the mouse retina as a model system to uncover the key factors responsible for dendrite development in defined neuronal subtypes. Bipolar cells (BC) are a class of interneurons found within the retina that relay visual information from photoreceptors to downstream neural circuits. Studies have shown there are 15 types of BCs in the mouse retina, with different BC types using distinct developmental strategies to achieve proper connectivity. Although the dendrite development of different BC types has been well-described, little is known about the molecular mechanisms that regulate this process within specific BC types. Using published single-cell RNA sequencing datasets and devising a sparse BC-type labeling approach, we identified Reelin as a key molecule that mediates dendrite development of BC type 7 (BC7), a subtype that undergoes extensive dendritic remodeling during retinal development. We found Reelin is preferentially expressed in BC7 compared to other BC types and localized to the somatodendritic region of BC7. Conditional deletion of Reelin results in smaller dendritic arbors, disrupts dendrite orientation, and alters spatial orientation of BC7 but not of other BC types. Additionally, disruption of Reelin leads to connectivity defects between BC7 and their synaptic partners, cone photoreceptors. Developmental analyses further revealed that Reelin is required during early stages of retinal circuit assembly, coinciding when the dendrites of BC7 undergo extensive remodeling. Taken together, these findings uncovered a new role for Reelin in regulating subtype-specific dendritic morphogenesis and synaptic connectivity during retinal development.

## INTRODUCTION

The mammalian nervous system contains hundreds of neuronal cell types, each characterized by unique structural and connectivity features that enable specialized circuit functions. During development, neurons undergo dynamic dendritic remodeling and refinement to acquire distinct morphologies and establish precise synaptic connections (Emoto, 2011; Metzger, 2010). The size, shape, and spatial organization of dendrites play an important role in determining how neurons establish connections with their presynaptic partners (Jan & Jan, 2010). Thus, the development of a stereotypical dendritic arbor is essential for the proper functioning of the nervous system, as abnormalities in dendrite branching and morphology have been observed in several neurodevelopmental and neurodegenerative disorders (Emoto, 2011; Kulkarni & Firestein, 2012). However, the complexity of neuronal circuitry in the brain presents a significant challenge to understanding how neurons acquire their unique size and shape.

The retina being an extension of the brain, provides an excellent system for studying dendrite development of different neuronal subtypes. Within the mammalian retina, bipolar cells (BCs) are a class of interneurons that relay visual information from photoreceptors to ganglion cells (Euler, Haverkamp, Schubert, & Baden, 2014). To date, there are 15 different BC types that have been well characterized with respect to their gene expression profiles, morphology, and connectivity (Behrens, Schubert, Haverkamp, Euler, & Berens, 2016; Haverkamp, Ghosh, Hirano, & Wassle, 2003; Shekhar et al., 2016). Among these, BC type 7 (BC7) is one of the most well-studied in the developing mouse retina (Dunn & Wong, 2012; Lee et al., 2011). In the adult mouse retina, cell bodies of BC7 reside in the inner nuclear layer (INL) and they extend their dendrites to the outer plexiform layer (OPL), where they form synaptic connections with cone photoreceptors (**Figure 1A**). During retinal development, studies by Reese and colleagues showed that the dendrites of BC7 neurons undergo extensive remodeling between postnatal day (P) 13 and adulthood (Lee et al., 2011). At P13, BC7 neurons extend an excess number of dendrites that contact multiple cone photoreceptors where neighboring BC7 often innervate the same cone terminals (Lee et al., 2011). See **Figure 1B**. However, by the end of synaptogenesis, the dendrites of BC7 neurons remodel their processes and refine their contacts such that there is minimal overlap between neighboring BC7 neurons, with each BC7 innervating a distinct population of cone photoreceptors as illustrated in **Figure 1B** (Lee et al., 2011). Subsequent work by Dunn and Wong demonstrated that not all BC types undergo the same degree of dendritic remodeling as BC7 during development (Dunn & Wong, 2012). Developmental analyses of distinct BC types revealed that some exhibit minimal dendritic remodeling, whereas others such as BC7 undergo extensive refinement. These findings suggest there must be distinct molecular mechanisms that control dendrite development in different BC types.

**Figure 1:**
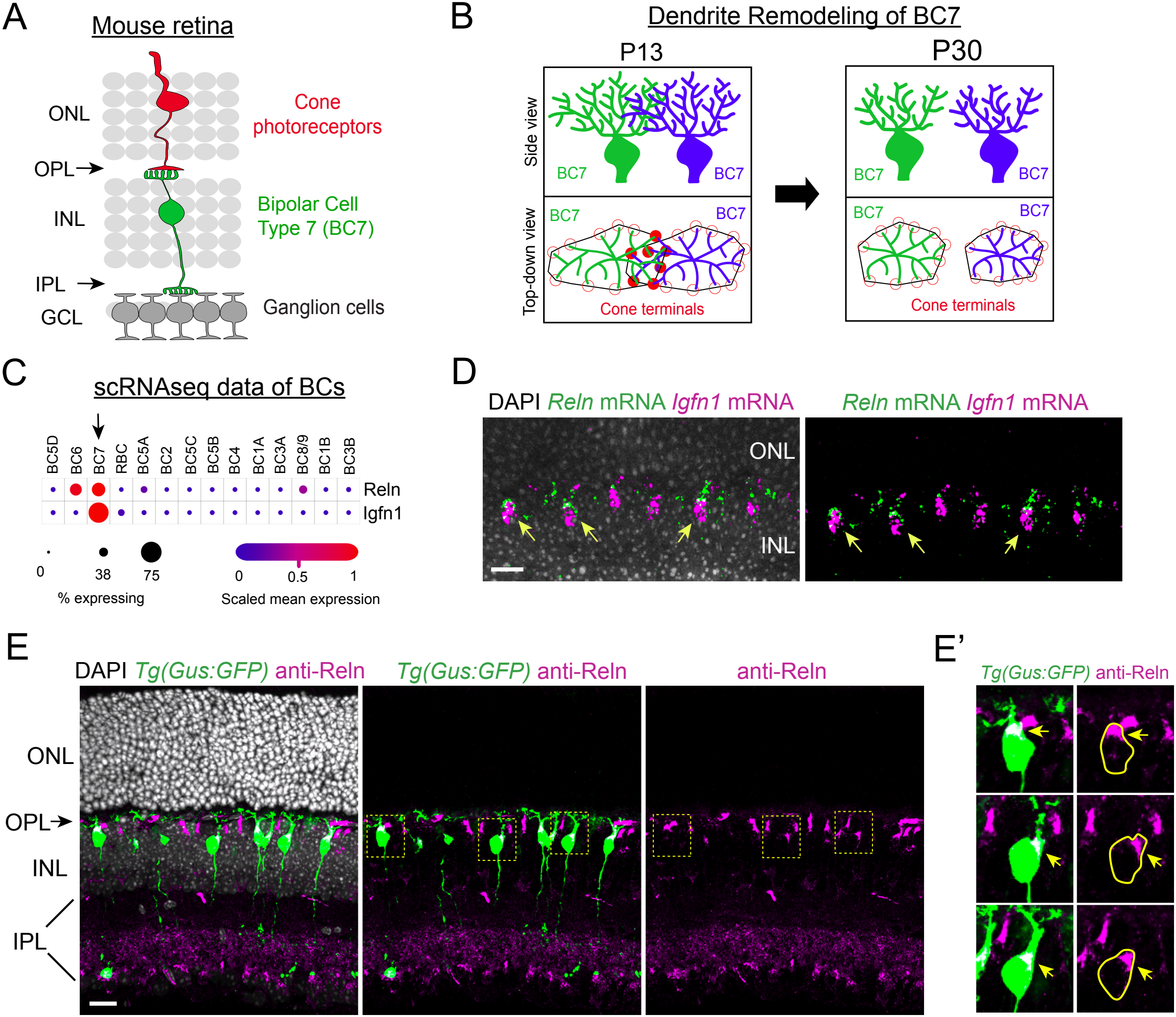
Reelin is expressed in BC7 neurons and localized to the somatodendritic region of the cell. **(A-E).** Schematic drawing of the mouse retina showing how bipolar cell type 7 (BC7) form synaptic connections with cone photoreceptors in the OPL via their dendrites and with ganglion cells in the IPL via their axon terminal (A). Dendrites of BC7 neurons are known to undergo remodeling during development from P13 to P30 (B). Dot expression plot using published single-cell RNA sequencing (scRNAseq) data reveals Reelin (Reln) is highly expressed in BC7 similar to the known BC7 marker, Igfn1 as depicted by arrow. *Reln* mRNA (shown in green) and *Igfn1* mRNA (shown in magenta) were detected via *in situ* hybridization and show expression in the same cell as depicted by yellow arrow in wild-type retinas at P30 (D). Reelin protein expression (magenta) is detected in BC7 neurons labeled in the *Tg(Gus:GFP)* reporter mouse line (green) at P30 (E). Zoomed in images of (E) dotted show Reelin localized to the somatodendritic region of BC7 neurons (E’). Abbreviations: ONL = outer nuclear layer, OPL = outer plexiform layer, INL = inner nuclear layer, IPL = inner plexiform layer, GCL = ganglion cell layer. Scale bar = 15μm.

In the present study, we uncovered a new role for Reelin in dendrite development of BC7 neurons. We found that Reelin is highly expressed in BC7 compared to other BC types and localized to the somatodendritic region of BC7 neurons. We conditionally deleted Reelin and employed a sparse-labeling approach to examine the effects of Reelin loss on dendrite morphology and connectivity. Loss of Reelin resulted in reduced dendritic territories, altered spatial orientation, and fewer cone contacts of BC7. Together, our findings demonstrate that Reelin contributes to the establishment of appropriate dendritic territories and photoreceptor connectivity of BC7 neurons, highlighting a new role for Reelin in the outer mouse retina.

## MATERIALS AND METHODS

### Mouse strains

All mouse procedures were approved by the Institutional Animal Care and Use Committee from Baylor College of Medicine. To conditionally delete Reelin in BC7 neurons, we obtained a floxed allele (*Reln^flox/flox^*) from Jackson laboratories which has been described previously (Lane-Donovan et al., 2015). These mice were crossed with *Tg(Grm6-cre)*, *Tg(MORF)*, and *Tg(Gus:GFP)* to generate *Tg(Grm6-cre;MORF;Gus:GFP;Reln^flox/flox^)* animals, which are referred to as Reln CKO. See **Table 1**. Both males and females were used in all experiments. Wild-type and heterozygous Reln animals served as controls in all experiments.

**Table 1:** List of reagents used in this study.

### Immunohistochemistry

Eyes were collected at various developmental time points and fixed for 60 minutes in 4% paraformaldehyde (PFA). Eye cups were dissected and sectioned at 20μm as described previously (Goswami-Sewell et al., 2023; Pourhoseini, Goswami-Sewell, & Zuniga-Sanchez, 2021). Slides were incubated in blocking buffer (10% normal goat serum, 1% BSA, 0.5% Triton X-100 in PBS) for 1 hour followed by primary antibody incubation at 4°C overnight. Slides were then washed three times with PBS for 10 min each and then incubated with secondary antibodies at 1:1000 dilution at 4°C overnight. Slides were then washed three times with PBS, stained with DAPI (1:1000), and sealed with Vectashield (Vector Laboratories). For wholemounts, eyes were fixed for 60 mins in 4% PFA and incubated in blocking buffer at 4°C overnight. Wholemounts were incubated in primary antibodies for 5 days at 4°C. The tissue was then washed three times in PBS for 30 minutes followed by incubation in secondary antibodies at 1:1000 dilution at 4°C overnight. Wholemounts were then washed three times in PBS for 30 minutes before sealing. See **Table 1** for a complete list of primary and secondary antibodies used for this study. Images were acquired using a Zeiss LSM 800 confocal microscope and analyzed with ImageJ version 1.54p and Imaris confocal software version 9.6.

### Histological quantification

For quantification, confocal images were collected from three different retinal sections from three different animals per group. Reelin staining was performed in all retinal sections in controls and Reln CKO to confirm loss of protein expression. Puncta with a diameter of 0.6µm was used to detect protein expression of Bassoon. Quantification of Bassoon was performed using the Imaris Spot feature.

### Dendrite Analyses

Dendrite morphology was analyzed from maximum-intensity projections of confocal image stacks using Fiji (ImageJ v1.54p) and Image J custom macros (Schindelin et al., 2012). Individual cells were segmented by thresholding, and convex hull area was measured as an estimate of dendritic field size. Dendritic arbors were skeletonized and analyzed relative to the soma center to determine angular distributions and preferred orientation. Group-average angular profiles, rose plots, and normalized convex hull occupancy maps were generated to compare dendritic field organization between the two groups. Complete details about the computational workflow and equations are provided in detail in the **Supplemental Text 1**. For each BC type and developmental stage, measurements were averaged using three different animals per genotype. Statistical tests and values are provided in the figure legend.

### RNAscope

Retinal sections were processed for *in situ* hybridization using RNAscope technology following manufacturer’s instructions (Advanced Cell Diagnostics). *Reln* and *Igfn1* mRNA were detected using probes listed in **Table 1**.

### Statistical analysis

All statistical tests were performed using GraphPad Prism version 9. Technical replicates from different retinal sections were averaged within each biological replicate from different animals. All statistical inferences were performed at the biological-replicate level to avoid pseudoreplication. Details on the statistical tests and significance are provided in the figure legend.

## RESULTS

### Reelin is expressed in BC7 neurons and localized to the somatodendritic region

To identify candidate molecules that mediate dendrite development in BC7 neurons, we analyzed published single-cell RNA sequencing (scRNAseq) data from isolated mouse retinas at P17 (Shekhar et al., 2016). We focused on genes that were preferentially enriched in BC7 neurons compared to other BC types. From our analysis, we identified Reelin (Reln), a secreted extracellular matrix glycoprotein to be highly expressed in BC7, similar to *Igfn1*, a known marker for BC7 neurons (Shekhar et al., 2016). See **Figure 1C**. As Reelin is known to mediate dendrite development in other regions of the central nervous system, we asked whether Reelin could have a similar role in BC7 during retinal development. To investigate the role of Reelin in BC7 neurons, we first examined Reelin expression by performing *in situ* hybridization and antibody staining in the mouse retina at P30. We found *Reln* mRNA co-localized with *Igfn1* mRNA, a known marker of BC7 neurons as shown in **Figure 1D**. At P30, *Igfn1* mRNA was distributed throughout the entire cell body of BC7 neurons, whereas *Reln* mRNA appears to be restricted to the top-most region of the cell (**Figure 1D**). Next, we examined Reelin protein expression in BC7 neurons using the *Tg(Gus:GFP)* reporter mouse line, which has been used previously to label BC7 neurons (Lee et al., 2011; Wassle, Puller, Muller, & Haverkamp, 2009). We found Reelin to be localized to the somatodendritic region of BC7 neurons as shown in **Figure 1E**. These findings demonstrate Reelin is expressed in BC7 neurons and localized to the somatodendritic region of BC7 in the adult mouse retina.

### Sparse labeling approach to study BC7 neurons in the mouse retina

Studying dendrite development in BC7 neurons presents several challenges. First, available reporter mouse lines often label multiple cells, making it difficult to distinguish the dendrites of individual neurons from those of neighboring cells (Wassle et al., 2009). Second, reporter mouse lines typically express cytosolic fluorescent proteins rather than membrane-targeted proteins, limiting the visualization of dendrite morphology at high resolution (Wassle et al., 2009). And third, previous studies of BC7 development used DiI labeling, which relies on injecting individual cells to sparsely label the processes from a single neuron (Lee et al., 2011). This approach is technically challenging particularly at early developmental stages. To overcome these limitations, we devised a new strategy to label and analyze the dendrites of individual BC7 neurons using available mouse lines. This approach involved crossing the *Tg(Grm6-cre)* mouse line (Hoon et al., 2015) with *Tg(MORF)* animals (Veldman et al., 2020) to generate *Tg(Grm6-cre;MORF)* mice, which sparsely labels a subset of BCs including BC7, with a membrane-bound V5 tag. To distinguish BC7 neurons from other BC types, we crossed *Tg(Grm6-cre;MORF)* mice with the known BC7 reporter mouse line, *Tg(Gus:GFP)* as illustrated in **Figure 2A**. BC7 neurons were double positive for anti-V5 and anti-GFP as shown in **Figure 2A**. Examples of sparsely labeled BC7 neurons using this approach are shown in retinal wholemount images in **Figure 2B** and retinal cross-sections in **Figure 2C**. These results show that we can use *Tg(Grm6-cre;MORF;Gus:GFP)* mice to sparsely label BC7 neurons and visualize their dendrite morphology in the mouse retina.

**Figure 2:**
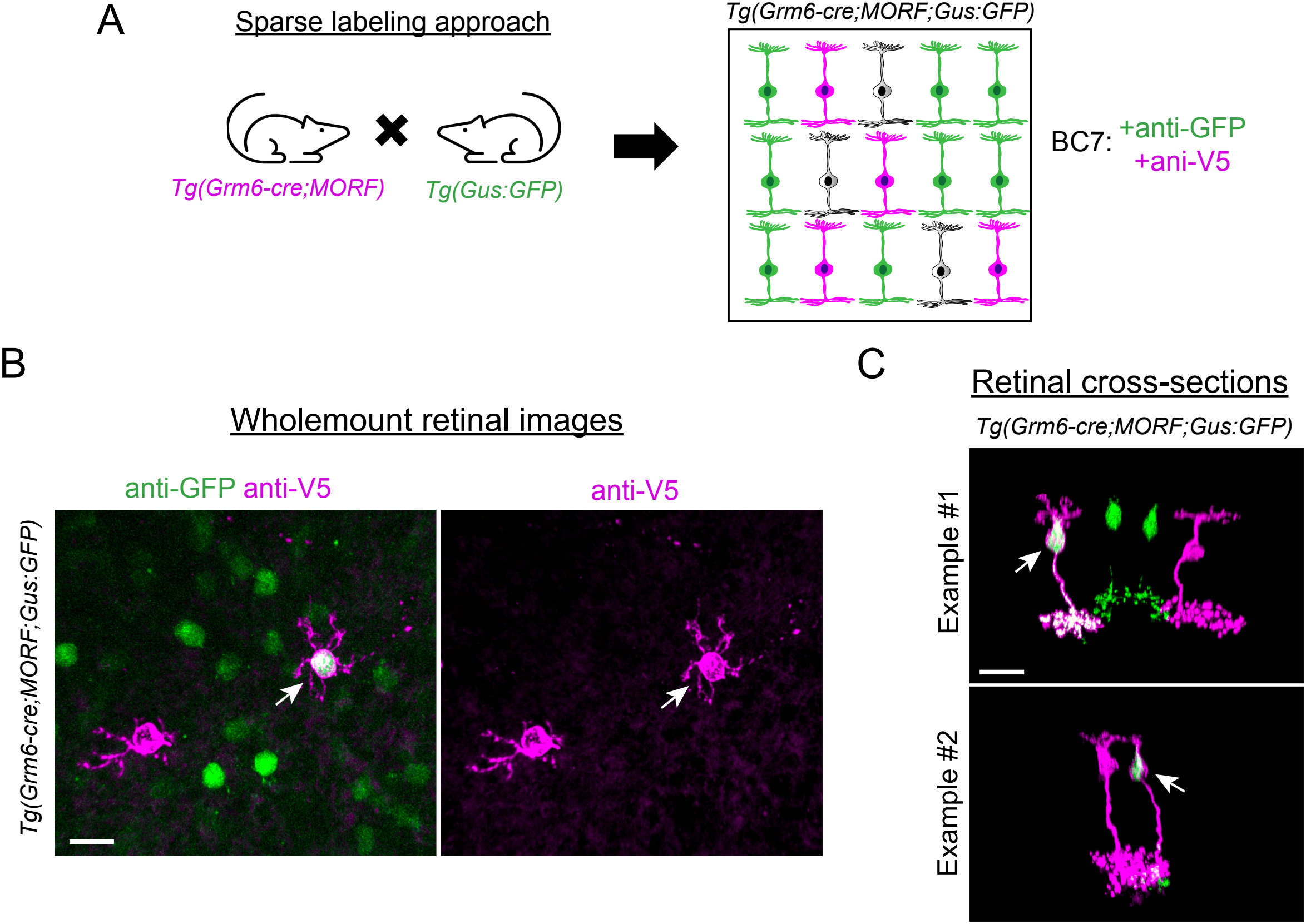
Sparse labeling approach of BC7 neurons using available transgenic mouse lines. **(A-C).** Schematic representation of the genetic strategy used to sparsely label BC7 in the mouse retina (A). *Tg(Grm6-cre;MORF)* animals were crossed with the *Tg(Gus:GFP)* reporter line to generate *Tg(Grm6-cre;MORF;Gus:GFP)* mice. BC7 neurons were identified as double positive for anti-GFP (green) and anti-V5 (magenta). Representative wholemount retinal images at P30 showing sparsely labeled BC7 neurons (white arrow) in *Tg(Grm6-cre;MORF;Gus:GFP)* animals (B). Examples of confocal images from retinal cross-sections at P30 showing sparsely labeled BC7 neurons (+GFP, +V5) depicted by white arrow from *Tg(Grm6-cre;MORF;Gus:GFP)* mice. Scale bar = 15μm.

### Deletion of Reelin does not alter retinal lamination or affect BC7 neuron survival

To investigate the role of Reelin in BC7 dendrite development, we crossed *Tg(Grm6-cre;MORF;Gus:GFP)* animals to a published floxed allele of Reelin (Lane-Donovan et al., 2015). We refer to this cross as Reln CKO. We first assessed whether loss of Reelin resulted in gross morphological defects by examining retinal lamination in both controls and Reln CKO (**Figure 3A,B**). We found no discernible differences in layer thickness of the outer nuclear layer (ONL), outer plexiform layer (OPL), inner nuclear layer (INL), or inner plexiform layer (IPL) between control and Reln CKO (**Figure 3B**). Next, we confirmed the loss of Reelin expression in BC7 neurons by performing antibody staining. Reelin protein expression was markedly reduced in Reln CKO retinas compared to controls at P30 (**Figure 3C**). Zoomed in regions of **Figure 3C** revealed a significant reduction of Reelin fluorescence signal within BC7 neurons (**Figure 3D**). To quantify this observation, we measured Reelin fluorescence intensity in BC7 from both control and Reln CKO retinas. This analysis confirmed a significant reduction in Reelin protein signal in BC7 neurons of Reln CKO animals relative to controls (**Figure 3D**). To determine whether loss of Reelin affected BC7 neuron survival, we quantified the total number of BC7 neurons labeled by the *Tg(Gus:GFP)* reporter in control and Reln CKO retinas at P30. We found no significant difference in the number of BC7 neurons between the two groups (**Figure 3E**). These data show that conditional deletion of Reelin does not disrupt retinal organization or compromise BC7 neuronal survival. Furthermore, our strategy effectively reduces Reelin expression in BC7, providing a suitable model for investigating its role in dendrite development.

**Figure 3:**
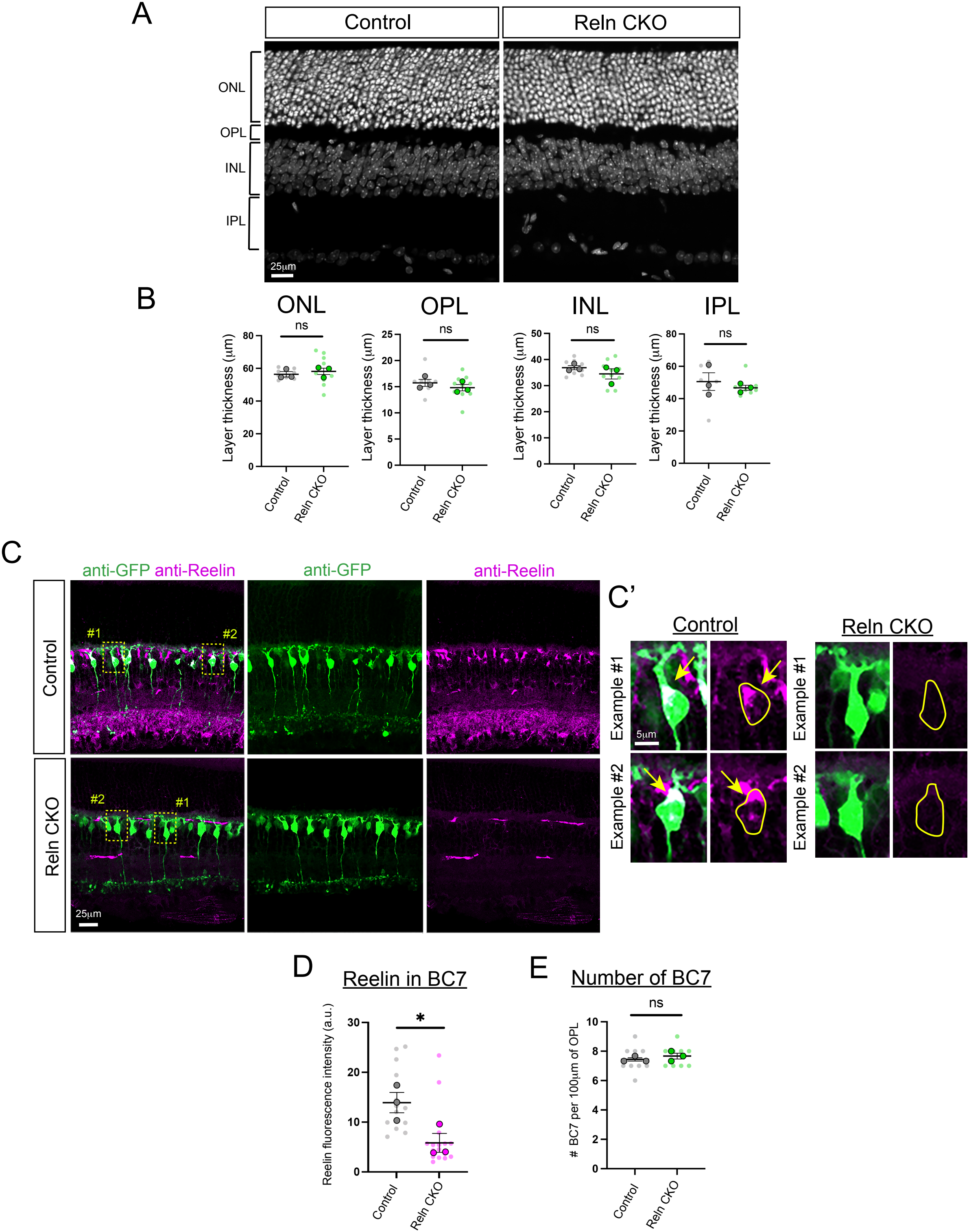
Deletion of Reelin does disrupt retinal lamination nor BC7 cell survival. **(A-D).** Retinal sections were stained with DAPI to visualize the different nuclear layers in controls and Reln CKO animals at P30 (A). Quantification of the different retinal layers from both controls and Reln CKO are shown in (B). Measurements were taken from three different retinal sections (small circles) from three different animals (large circles) per group. Data are represented as the mean values ± SEM from the different animals and statistical significance was determined using an unpaired two-tailed Student’s t test. ns p > 0.05. Abbreviations: ONL = outer nuclear layer, OPL = outer plexiform layer, INL = inner nuclear layer, IPL = inner plexiform layer in (B). Confocal images of retinal sections stained with anti-GFP (green) and anti-Reelin (magenta) in controls and Reln CKO animals at P30 (C). Zoomed in images of BC7 neurons depicted as yellow dotted boxes in (C) are shown in (C’). BC7 neurons show high levels of Reelin protein expression (magenta) in the somatodendritic region of the cell as depicted by yellow arrow in controls (C’). However, Reelin protein expression becomes undetectable in Reln CKO animals (C’). Quantification of the Reelin fluorescence intensity in BC7 neurons in both controls and Reln CKO are shown in (D). A total of 14 BC7 neurons from three different control animals and 16 BC7 neurons from three different Reln CKO animals were used for quantification in (D). Individual neurons are shown as small circles and the mean values from different animals are shown as big circles. Statistical significance was determined using an unpaired two-tailed Student’s t test. *p < 0.05. The total number of BC7 neurons per 100μm of OPL length were counted in both controls and Reln CKO animals in (E). Three different retinal sections (small circles) from three different animals (big circles) were used for quantification. Data are represented as mean values ± SEM from the different animals with statistical significance determined using an unpaired two-tailed Student’s t test. ns p > 0.05. Scale bars are shown for each figure.

### Loss of Reelin disrupts dendritic morphology of BC7 but not rod bipolars

We next investigated how loss of Reelin affects the dendrite morphology of BC7 using our sparse labeling approach. At P30, we found BC7 neurons exhibited markedly smaller dendritic arbors than those in control retinas (**Figure 4A**). Quantification of the dendritic field area revealed a nearly 50% reduction in Reln CKO mice compared to controls (**Figure 4B**). To further characterize these morphological changes, we performed a rose plot and convex hull heat map analyses to assess dendritic orientation and spatial distribution, respectively (**Figure 4C,D**). In control retinas, BC7 dendrites exhibited a broad and relatively uniform angular distribution, with processes extending in all directions as shown in **Figure 4C**. In contrast, loss of Reelin altered the angular distribution of BC7 dendrites, resulting in less uniform coverage of the dendrites (**Figure 4C**). We then examined the spatial distribution of BC7 dendrites in control and Reln CKO retinas (**Figure 4D**). Dendrites in control animals displays a relatively symmetric distribution around the soma, whereas BC7 dendrites in Reln CKO mice exhibited a more asymmetric spatial arrangement (**Figure 4D**). Together, these results indicate that Reelin is required for the normal outgrowth and organization of BC7 dendrites. We then addressed whether Reelin plays a similar role in other BC types, focusing on rod bipolars, which are also labeled in the *Tg(Gus:GFP)* reporter line (Wassle et al., 2009). We analyzed dendritic morphology of rod bipolars from both control and Reln CKO retinas, and found no significant differences in dendritic field area, orientation, and spatial distribution between the two groups (**Supplemental Figure 1**). Consistent with these findings, published scRNAseq data indicate that Reelin is expressed at relatively lower levels in rod bipolars compared to BC7 as shown in **Figure 1C** (Shekhar et al., 2016). These results support a cell-autonomous role for Reelin in regulating dendrite development in BC7 neurons and not in rod bipolars.

**Figure 4:**
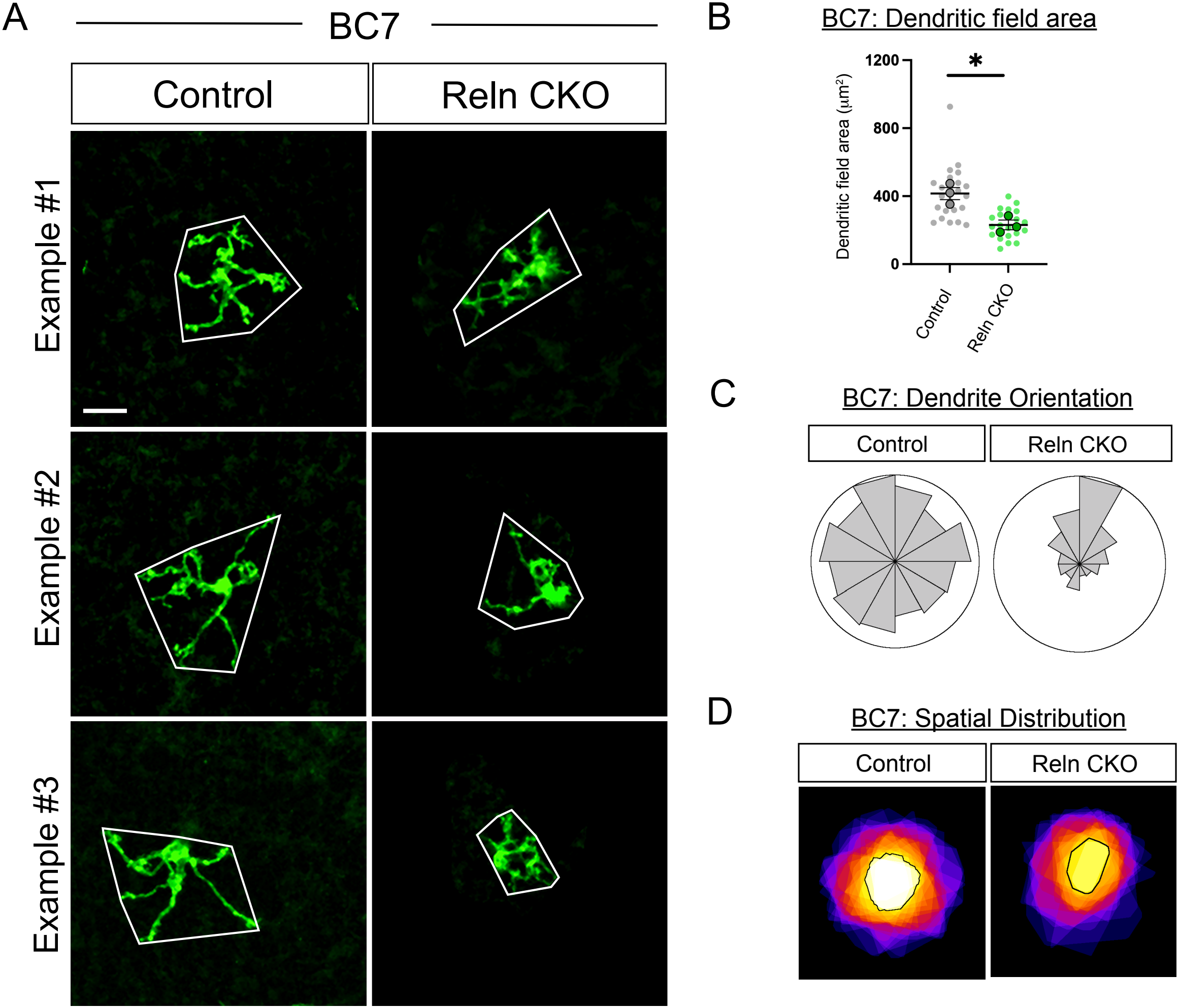
Loss of Reelin results in abnormal dendrite morphology of BC7 neurons in the mouse retina. **(A-B).** Wholemount retinal images at P30 showing three representative examples of the dendrites from sparsely labeled BC7 neurons in controls and Reln CKO (A). Quantification of the dendritic field area of BC7 neurons from controls and Reln CKO depicted as white polygons in (A) are shown in (B). Dendrite orientation of BC7 neurons from controls and Reln CKO are shown in (C). Heat map showing the spatial distribution of the dendrites from BC7 neurons in controls and Reln CKO (D). Warmer colors indicate regions of greater overlap with cooler colors indicating less overlap. A total of 24 BC7 neurons from three different control animals and 23 BC7 neurons from three different Reln CKO animals were used for quantification in (B-D). Individual values from BC7 neurons are represented as small circles whereas the mean values ± SEM from the different animals are shown as big circles (B). Statistical significance was determined using an unpaired two-tailed Student’s t test. *p < 0.05. Scale bar = 5μm.

### Disruption of Reelin results in connectivity defects between cone photoreceptors and BC7 neurons

Next, we asked whether the dendritic abnormalities observed in BC7 neurons due to loss of Reelin leads to connectivity defects with their known synaptic partners, cone photoreceptors. To answer this question, we stained mouse retinas at P30 with the cone photoreceptor marker, anti-CAR and quantified the number of cone terminal contacted by individual BC7 neurons (**Figure 5A**). We found that BC7 neurons in Reln CKO retinas contacted significantly fewer cone terminals than those in control animals (**Figure 5B**). In control mice, BC7 neurons typically contacted approximately 5-8 cone terminals, whereas in Reln CKO mice this number was reduced to 4-6 cone terminals (**Figure 5B**). We also observed an increase in the number of BC7 dendrites that did not contact cone terminals (referred to as free-floating dendrites) in Reln CKO compared to controls (**Figure 5C**). We then asked whether these connectivity defects were associated with changes at the cone synapse. To investigate this possibility, we examined expression of the known pre-synaptic marker, Bassoon (Dick et al., 2003). In the mouse retina, Bassoon is localized to the OPL and expressed in both the terminals of rod and cone photoreceptors as shown in controls in **Figure 6A,A’** (Pourhoseini et al., 2021). Bassoon protein staining appears as a puncta-like structure around 0.6μm in diameter and correlates with the number of synaptic sites (Mattos et al., 2026; Perez et al., 2026). Rod terminals are innervated by a single dendrite from a rod bipolar and contain one single synaptic site, whereas cone terminals are innervated by different BC types and contain multiple synaptic sites (Wassle, 2004). To determine whether loss of Reelin altered synaptic organization at cone terminals, we quantified the number of Bassoon (Bsn) puncta within cone terminals labeled by anti-CAR (**Figure 6B**). Control retinas contained an average of 4.24 Bsn puncta per cone terminal, whereas Reln CKO retinas contained an average of 3.90 Bsn puncta per cone terminal (**Figure 6B**). Although this difference did not reach statistical significance, we observed a shift in the number of Bsn puncta per cone terminal in Reln CKO retinas compared with controls (**Figure 6C**). For example, cone terminals containing 3 Bsn puncta were more frequent in Reln CKO retinas (31%) than in control retinas (11%), whereas those with 4 Bsn puncta were less frequent in Reln CKO retinas (50%) than in controls (63%) (**Figure 6C**). The reduced number of cone contacts and altered protein expression of presynaptic Bassoon are consistent with the idea that loss of Reelin disrupts the normal connectivity between BC7 neurons and cone photoreceptors.

**Figure 5:**
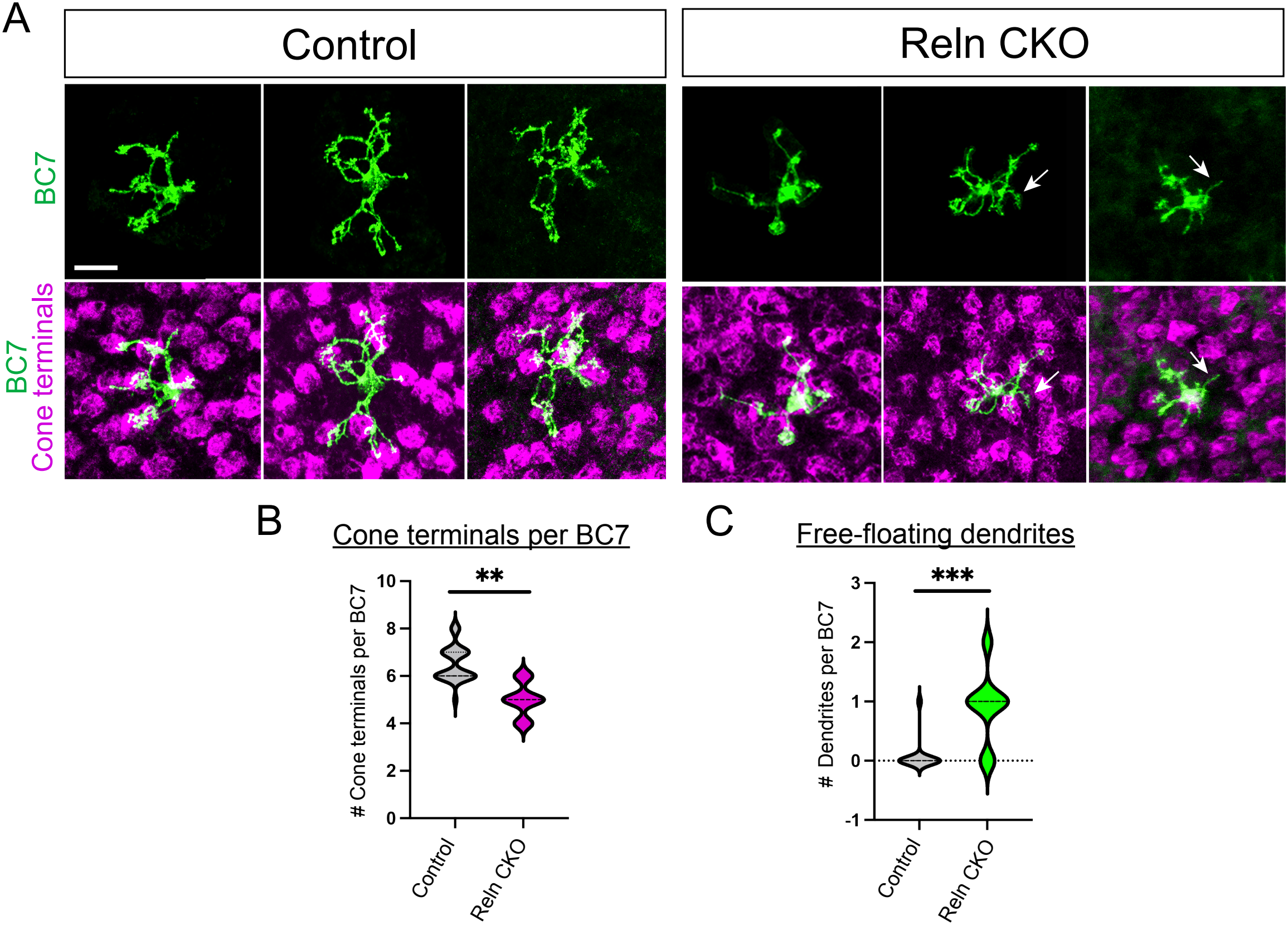
Dendrites of BC7 neurons innervate fewer cone photoreceptors in the absence of Reelin. **(A-C).** Retinas from controls and Reln CKO animals at P30 were stained with anti-GFP and anti-V5 to label BC7 neurons but only the V5 signal (shown in green) is presented in (A). They were also stained with anti-CAR to label the terminals of cone photoreceptors shown in magenta in (A). Top panel consists of three representative examples of the dendrites from BC7 neurons (A). Bottom panel are the merged images of the BC7 neurons (shown in green) along with the cone terminals (shown in magenta) in (A). Free floating dendrites are referred to as dendritic processes that do not innervate a cone terminal as depicted by white arrow in (A). Violin plots show the number of cone terminals innervated by a single BC7 neuron in (B). The number of free-floating dendrites per BC7 neuron are presented in (C). A total of 29 BC7 neurons from three different control animals and 17 BC7 neurons from three different Reln CKO animals were used for quantification. Statistical significance was determined using the mean values from the different animals and based on an unpaired two-tailed Student’s t test. **p < 0.01, ***p < 0.001. Scale bar = 5μm.

**Figure 6:**
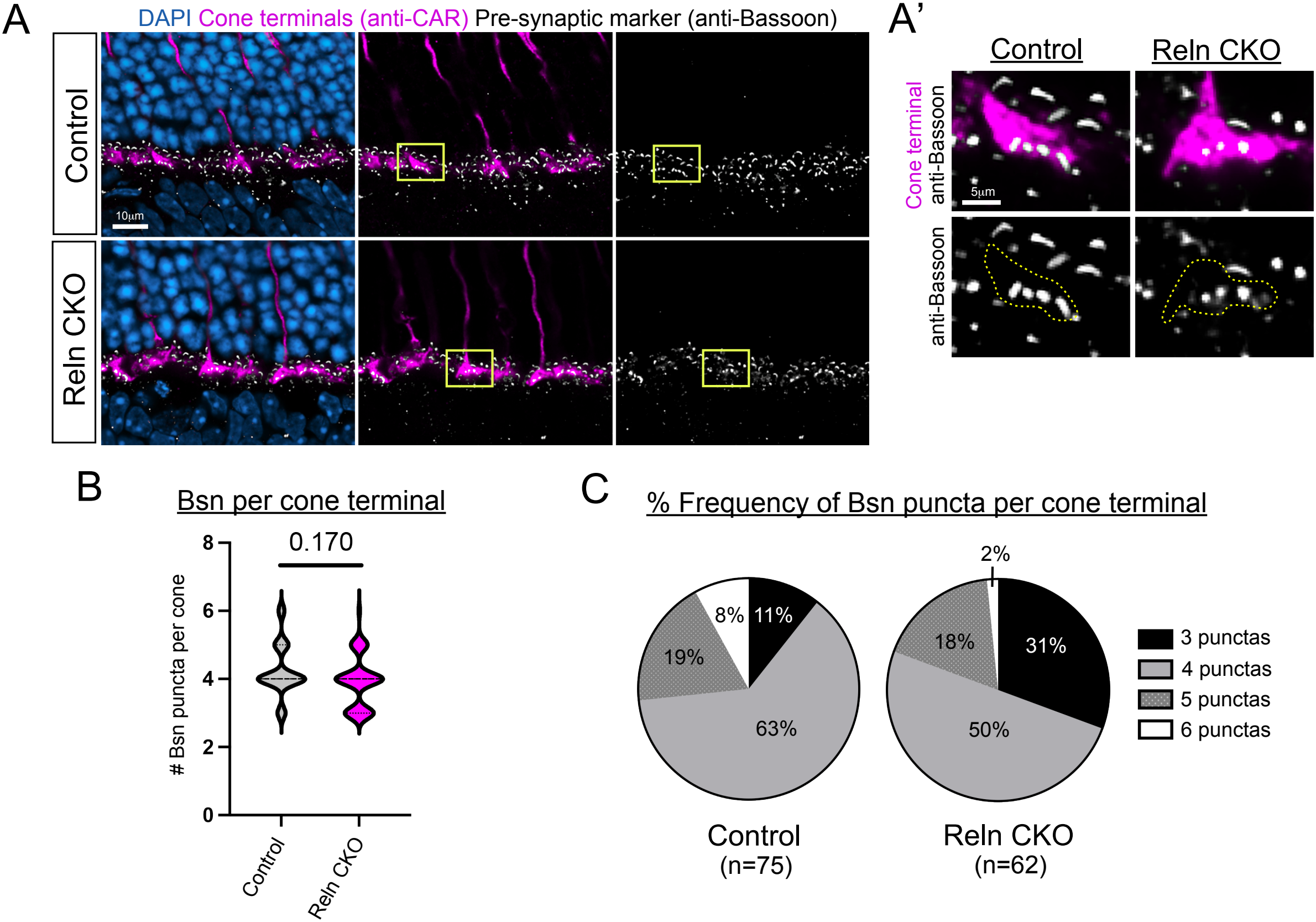
Changes in pre-synaptic Bassoon expression in cone terminals with loss of Reelin. **(A-C).** Retinas from controls and Reln CKO animals at P30 were stained with the pre-synaptic marker, Bassoon (shown in white) and anti-CAR (shown in magenta) to label cone terminals in (A). Zoomed in images of cone terminals with Bassoon (Bsn) protein expression (yellow boxes) are shown in (A’). The total number of Bsn puncta per cone terminal (yellow dashed outline) were quantified and statistical significance was determined by an unpaired two-tailed Student’s t test (B). Percent frequency of Bsn puncta per cone terminal in controls (n=75 cone terminals) and Reln CKO (n=62 cone terminals) are shown in (C). Nuclei was stained with DAPI (blue) to show the different retinal layers in (A). Scale bars are shown for each figure.

### Developmental analysis of dendrite morphology of BC7 neurons in Reelin CKO

To determine when Reelin is required for dendrite development in BC7 neurons, we performed a developmental analysis of Reelin expression and dendritic morphology in control and Reln CKO retinas. We first examined Reelin protein expression at P9 and P13 to identify the earliest time point at which efficient cre-mediated recombination occurs in Reln CKO animals. At P9, Reelin protein expression remained high in Reln CKO retinas comparable to that observed in control retinas (**Supplemental Figure 2A**). In contrast, by P13, Reelin protein levels were reduced in Reln CKO retinas relative to controls (**Figure 7A**). To quantify these observations, we measured Reelin fluorescence intensity within BC7. Our analysis revealed not change between controls and Reln CKO at P9 (**Supplemental Figure 2B**) but a downward trend at P13 (**Figure 7B**), suggesting that this time point marks the onset of Reelin depletion in BC7 neurons. Given the reduction of Reelin expression at P13, we next examined BC7 dendrite morphology at this developmental stage in both control and Reln CKO retinas (**Figure 7C**). We found that dendritic arbors of BC7 in Reln CKO were already beginning to exhibit a reduction in size, altered orientation, and impaired spatial distribution compared with controls (**Figure 7D-F**). Although less pronounced than the phenotype observed at P30, these early morphological changes suggest that Reelin is required from P13 to P30 to mediate dendritic remodeling of BC7 neurons.

**Figure 7:**
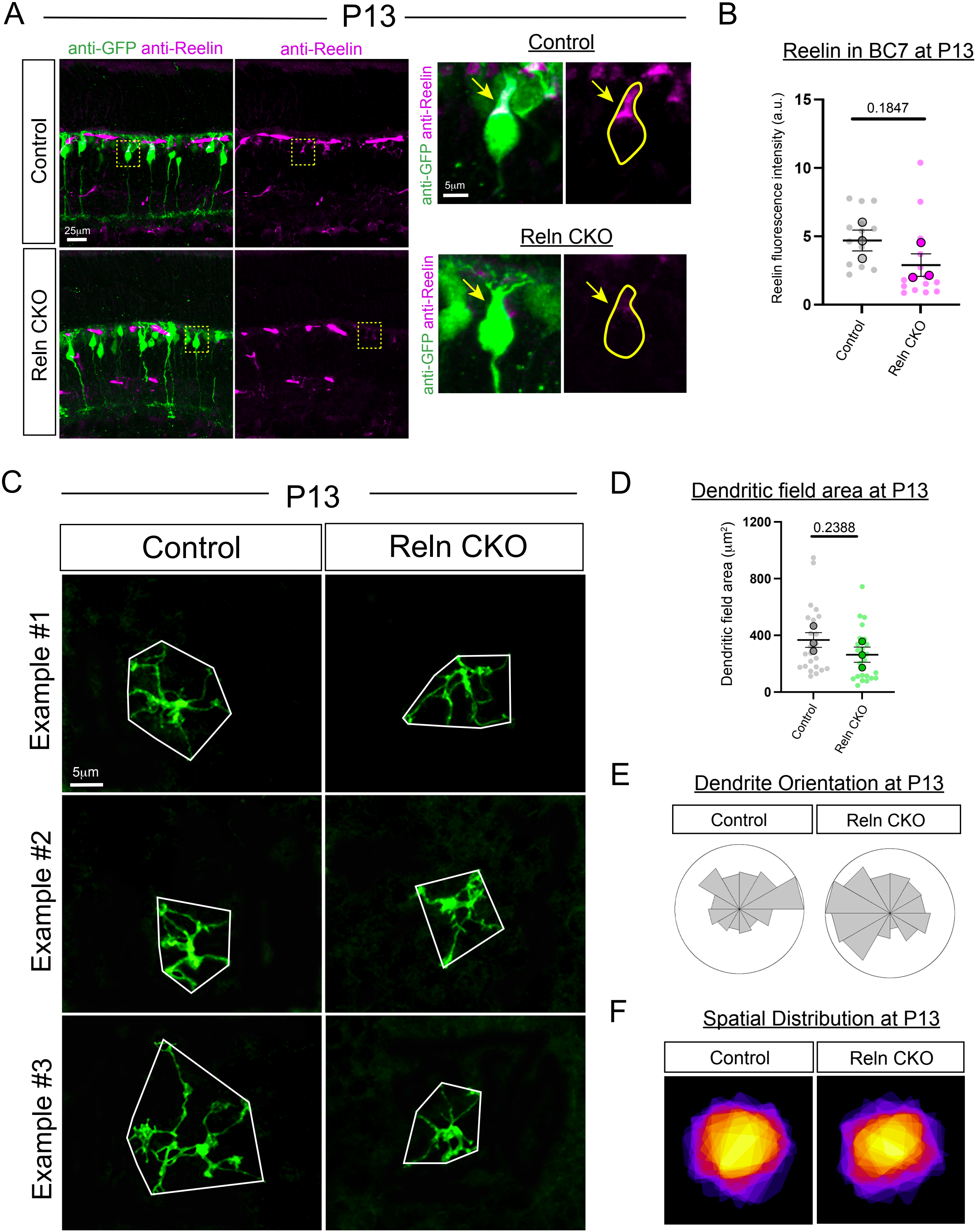
BC7 neurons begin to lose Reelin protein expression at P13 and display altered dendrite morphology. **(A-F).** Retinas were stained with anti-GFP (shown in green) and anti-Reelin (shown in magenta) from both controls and Reln CKO at P13 (A). Zoomed in regions of the yellow dotted boxes in the left panel are shown on the right panel (A). Reelin protein expression is reduced in the somatodendritic region of BC7 neurons in Reln CKO compared to controls as depicted by yellow arrows in (A). Quantification of Reelin fluorescence intensity per BC7 is shown in (B). A total of 14 BC7 neurons from three different controls and 15 BC7 neurons from three different Reln CKO animals were used for quantification. Confocal images of retinal sections show smaller dendrites in Reln CKO animals compared to controls at P13 (C). Quantification of the dendritic field area shown as white polygons in (C) are presented in (D). A total of 23 BC7 neurons from three different controls and 23 BC7 neurons from three different Reln CKO animals were used for quantification. Individual BC7 measurements are presented as small circles and the mean values from different animals are shown as big circles in (B) and (D). Statistical significance was determined using the mean values from the different animals and based on an unpaired two-tailed Student’s t test with p-values shown on the graphs. Dendrite orientation of BC7 neurons from controls and Reln CKO at P13 are shown in (E). Heat map showing the spatial distribution of the dendrites from BC7 neurons are shown in (F). Warmer colors indicate regions of greater overlap with cooler colors indicating less overlap. Scale bars are shown for each figure.

## DISCUSSION

Our study identified a previously unrecognized role for Reelin in regulating dendritic remodeling of BC7 neurons during retinal development. Distinct BC types employ different developmental strategies to establish their dendritic arbors and connectivity, with BC7 undergoing extensive remodeling during development (Dunn & Wong, 2012; Lee et al., 2011). We found that Reelin is highly expressed in BC7 neurons and that the protein is localized to the somatodendritic region of the cell. To investigate the function of Reelin, we combined sparse labeling with conditional gene deletion to selectively remove Reelin from BC7 neurons and at the same time visualize their dendritic processes from a single neuron. Our findings demonstrate that loss of Reelin disrupts BC7 dendritic morphology and alters their connectivity with cone photoreceptors. Furthermore, we show that Reelin is required during developmental stages when BC7 dendrites undergo extensive remodeling. Taken together, these results identify Reelin as a key regulator of dendrite development in a specific BC type during retinal development.

### Dendrite development of different BC types

Similar to other regions of the central nervous system, BCs in the mammalian retina display remarkable heterogeneity in both morphology and connectivity. Individual BC types are known to extend their dendrites and axons to distinct layers within the outer and inner retina, respectively (Euler et al., 2014). Previous studies have shown that different BC types use distinct developmental strategies to establish connections with their appropriate synaptic partners. For example, BC type 1B (BC1B) is the only known BC type that lacks dendrites in the OPL and does not form synapses with cone photoreceptors in the adult mouse retina (Della Santina et al., 2016; Shekhar et al., 2016). Work by Wong and colleagues further demonstrated that BC1B neurons initially extend dendrites into the nascent OPL, similar to other BC types, but subsequently retract these processes until all processes are confined to the IPL (Della Santina et al., 2016). In addition, studies by Dunn and Wong revealed that even among BC types known to innervate cone photoreceptors, distinct developmental mechanisms underlie dendritic targeting and connectivity (Dunn & Wong, 2012). Unlike BC7 neurons that undergo extensive dendritic remodeling during development, BC type 6 (BC6) neurons achieve dendritic targeting through a more direct developmental strategy with relatively little remodeling (Dunn & Wong, 2012). Recent advancements in scRNAseq have revealed unique transcriptional profiles among the distinct BC types. Importantly, many of these genes that are selectively enriched in specific BC populations have been shown to regulate connectivity with photoreceptors (Mattos et al., 2026; Pourhoseini et al., 2021). Based on these findings, we hypothesized that cell type-specific expression of these molecules may regulate dendrite development and connectivity during retinal circuit assembly. In this present study, we focused on Reelin because of its enriched expression in BC7 neurons relative to other BC types. However, numerous other genes exhibit highly restricted expression patterns among BC populations, and the functions of these remain largely unknown. Future studies examining these other candidate genes may provide additional insights into the molecular mechanisms that generate the heterogeneity of BC types in the developing mammalian retina.

### Reelin in the developing nervous system

Reelin is a secreted extracellular matrix glycoprotein with well-established roles in neurodevelopment. In the brain, Reelin regulates neuronal migration (D’Arcangelo et al., 1995), cortical lamination (Rice & Curran, 2001; Tissir & Goffinet, 2003), and dendrite development (Jossin & Goffinet, 2007; Niu, Renfro, Quattrocchi, Sheldon, & D’Arcangelo, 2004). Reelin signaling is mediated through the receptors very low-density lipoprotein receptor (Vldlr) and apolipoprotein E receptor 2 (ApoER2), leading to phosphorylation of the intracellular adaptor protein, Disabled-1 (Dab1) (Niu et al., 2004). Activation of this signaling pathway results in cytoskeletal re-organization and promotes remodeling of neuronal processes (Jossin & Goffinet, 2007). For example, studies in the hippocampus have demonstrated that loss of Reelin signaling impairs dendritic growth, orientation, and branching complexity (Niu et al., 2004). Despite extensive investigation of Reelin in the brain, its role in the retina remains comparatively understudied. Previous work has shown that Reelin is expressed in bipolars, amacrine cells, and ganglion cells in the adult mouse retina (Rice et al., 2001). In addition, Dab1, a key downstream component of the Reelin pathway, is expressed in a subset of amacrine cells that form synaptic connections with rod bipolars in the inner retina (Rice et al., 2001). Studies by Curran and colleagues demonstrated that germline deletion of Reelin (also known as *Reeler* mice) results in synaptic defects within the inner retina (Rice et al., 2001). Specifically, loss of Reelin disrupts connectivity between Dab1-expressing amacrine cells and rod bipolars, leading to retraction of axon terminals from rod bipolars and impaired *in vivo* retinal responses (Rice et al., 2001). These findings established an important role for Reelin in synapse formation within retinal circuits. However, the function of Reelin in other retinal cell types including bipolars had remained largely unexplored. By taking advantage of a recently developed floxed allele of Reelin and other available mouse lines, we were able to investigate the cell type-specific requirements for Reelin during retinal circuit development. Our results demonstrate that Reelin is required for normal dendritic development of BC7 neurons and suggest that Reelin signaling contributes to the establishment of appropriate connectivity between BC7 neurons and cone photoreceptors. Interestingly, published scRNAseq data indicate that Vdldr, a known Reelin receptor, is highly expressed in the mouse retina (Li et al., 2024). Expression of Vldlr has been reported in both BC7 neurons and cone photoreceptors at adult stages. This observation raises important questions regarding the mechanism by which Reelin regulated BC7 dendrite development. One possibility is that Reelin produced by BC7 neurons acts in a cell-autonomous manner through Vldlr signaling within BC7 neurons themselves in an intrinsic mechanism to regulate dendrite development. Alternatively, Reelin secreted by BC7 neurons may signal to neighboring cone photoreceptors through Vldlr, thereby influencing dendritic growth and synaptic connectivity through a non cell-autonomous mechanism. Distinguishing between these two possibilities will require future studies involving cell type-specific deletion of Reelin receptors and downstream signaling components.

In summary, our findings reveal a new role for Reelin in regulating dendrite development and synaptic connectivity of BC7 neurons in the developing mouse retina. These results expand our understanding of how cell type-specific molecular programs govern the development of retinal circuits. Future studies will focus on defining the downstream signaling mechanisms through which Reelin regulates BC7 dendritic remodeling and in identifying additional molecular regulators that control dendrite development across different BC types.

## Data Availability Statement

The data that support the findings of this study are available from the corresponding author upon reasonable request.

## Acknowledgments

This work was supported by the National Eye Institute (P30EY002520) and an unrestricted grant from Research to Prevent Blindness to the Department of Ophthalmology.

---

**Supplemental Figure 1: Dendrites of rod bipolars do not display altered dendrite morphology due to loss of Reelin (A-D).** Three representative examples of the dendrites of rod bipolars from controls and Reln CKO at P30 are shown in (A). Measurements of the dendritic field area depicted as white polygons in (A) are shown in (B). Rose plots displaying dendrite orientation of rod bipolars from controls and Reln CKO are shown in (C). Spatial distribution of the dendrites from rod bipolars are presented as a heat map with warmer colors indicating greater overlap and cooler colors displaying less overlap. A total of 19 rod bipolars from three different control animals and 15 rod bipolars from three different Reln CKO animals were used for quantification in (B-D). Individual values from different rod bipolars are presented as small circles and mean values from the different animals are represented as big circles (B). Statistical significance was determined using an unpaired two-tailed Student’s t test. ns p > 0.05. Scale bar = 5μm.

**Supplemental Figure 2: Reelin remains highly expressed in BC7 neurons in Reln CKO similar to controls at early developmental time points (A-B).** Retinas from both controls and Reln CKO animals at P9 were stained with anti-GFP (shown in green), anti-Reelin (shown in magenta), and DAPI (shown in white) in (A). Quantification of the Reelin fluorescence intensity per BC7 are shown in (B). A total of 15 BC7 neurons from three different control animals and 17 BC7 neurons from three different Reln CKO animals were used for quantification. Measurements from individual BC7 neurons are shown as small circles and the mean from different animals are presented as big circles. Statistical significance was determined using an unpaired two-tailed Student’s t test. ns p > 0.05. Scale bar = 25μm.

**Supplemental Text 1:** Description of pipeline for dendrite analyses including step-by-step instructions and equations.

