## Supplementary figures and images for "Reelin regulates subtype-specific dendritic remodeling and connectivity of bipolar cells in the developing mouse retina"

### Supplemental Figure 1

Supplemental Figure 1

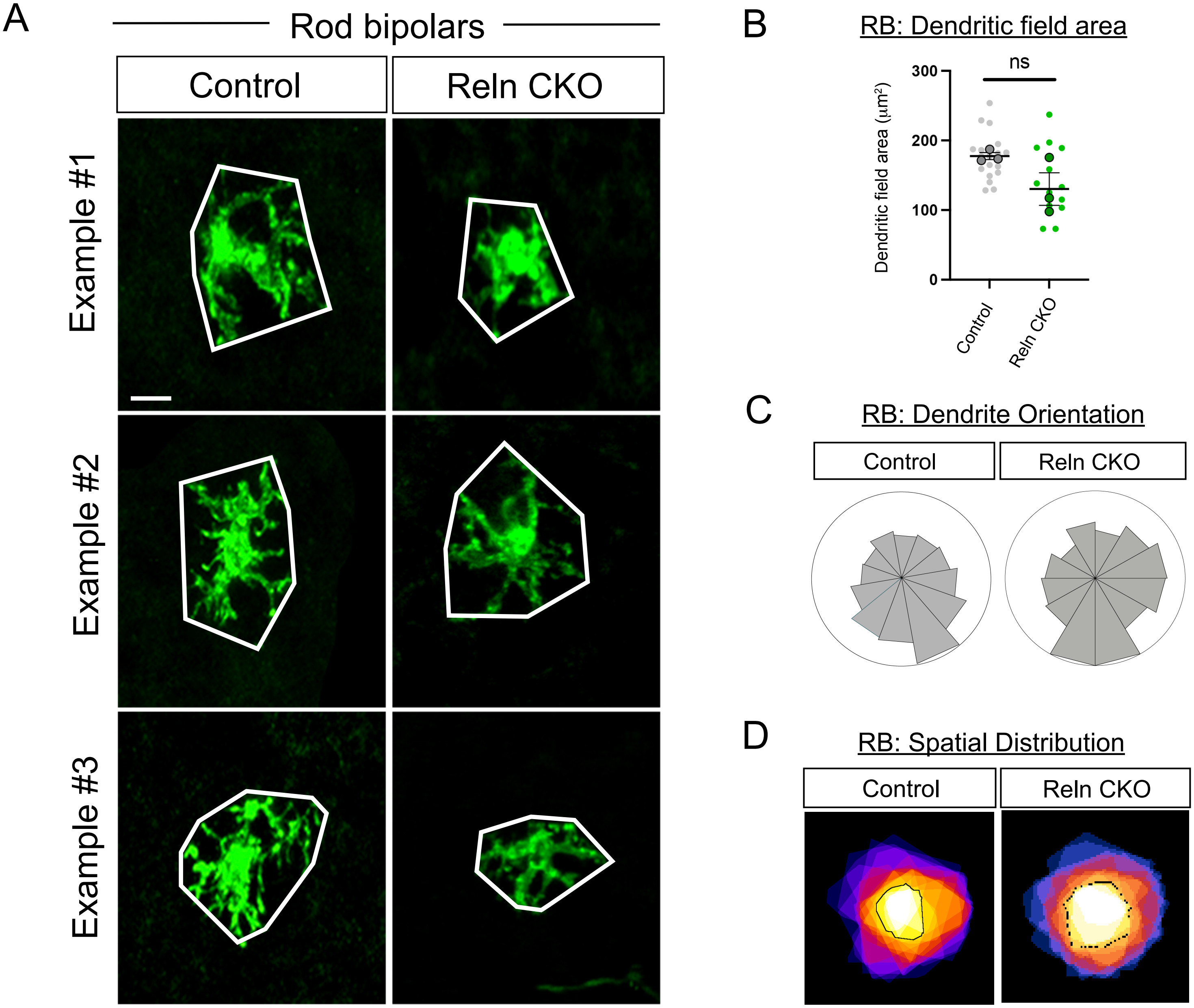

### Supplemental Figure 2

Supplemental Figure 2

A

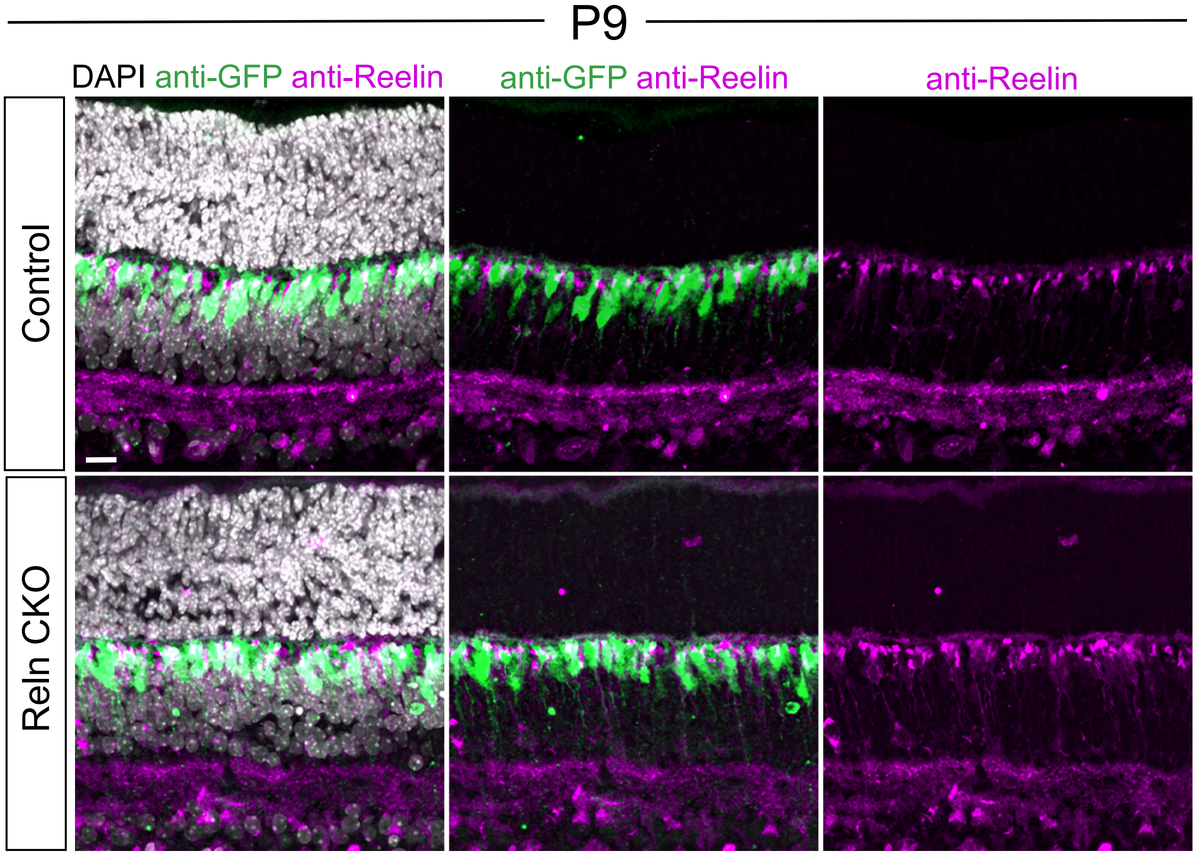


B

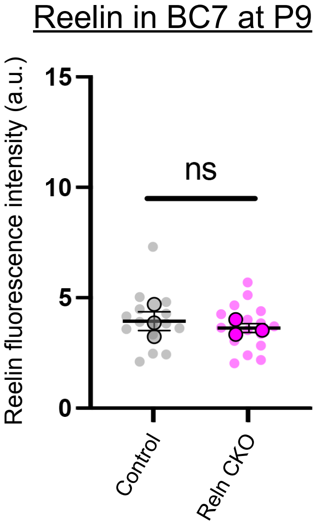
