## Supplemental Text 1 for "Reelin regulates subtype-specific dendritic remodeling and connectivity of bipolar cells in the developing mouse retina"

Dendrite Analysis Pipeline

### Image preparation and segmentation

Dendrite analysis was performed using Fiji (ImageJ 1.54p) and custom ImageJ macros (Schindelin et al., 2012). Confocal z-stacks were converted to two-dimensional maximum-intensity projections and cropped to individual cells while retaining the dendritic arbor and surrounding background. Spatial calibration was obtained from image metadata. The soma center was manually annotated on the original projection and saved as a point **region of interest (**ROI). The resulting mask was used for convex hull selection and skeletonization.

Image processing was performed on duplicate projections converted to 8-bit grayscale. Intensity thresholds were manually adjusted for each image to retain cell-associated staining while minimizing background signal. Thresholding generated binary masks containing the soma and dendritic processes. For images with higher background, an ROI was manually drawn around the visible dendritic arbor, and pixels outside the ROI were removed.

Threshold-positive objects were identified using Fiji’s Analyze Particles function with size range of 0–Infinity, a circularity range of 0–1, and exclusion of objects intersecting the image boundary. The cell-associated object was selected manually, and its convex hull was generated using convex hull Edit → Selection → Convex Hull command. The area enclosed by the hull was measured using Analyze → Measure and expressed in µm² using the image’s spatial calibration. The soma-center point and hull ROI were saved for subsequent measurements and spatial mapping.

### Angular distribution of dendritic skeleton pixels

Binary threshold images were skeletonized using Fiji’s two-dimensional Skeletonize function. Foreground skeleton pixels were assigned angular positions relative to the soma center, with 0° corresponding to image right, 90° corresponding to image up, and angles increasing counterclockwise. Pixels located less than 5 image pixels from the soma center were excluded. Remaining pixels were assigned to 72 angular bins of 5° each. The fraction in bin k was calculated as:

$$f_{k} = \frac{n_{k}}{\sum_{j = 1}^{72} n_{j}}$$

where n_k_ denotes the number of included skeleton pixels in bin k. These fractions characterize the soma-centered angular distribution of the projected skeleton. Because the exclusion criterion was defined in image pixels, the physical exclusion radius depended on pixel calibration. The original analysis did not exclude the soma using a manually drawn soma outline.

### Directionality and preferred angle

Directional concentration was summarized by the mean resultant length, or vector strength, R. Circular components C and S were calculated as the fraction-weighted means of the cosine and sine of the 5° bin-center angles, respectively. Vector strength was calculated as:

$$R = \sqrt{C^{2} + S^{2}}$$

The preferred angle was obtained using atan2(S, C) and expressed between 0° and 360°. Circular variance was calculated as 1 − R. Values of R approaching 1 indicate concentration toward a single direction. Values approaching 0 indicate weak net first-order directional bias and can arise from either broad distributions or opposing angular peaks.

### Angular profiles and rose plots

Individual angular fractions and group-average fractions were used to construct angle-versus-fraction profiles. Group profiles were calculated by averaging the normalized fractions of individual cells at each 5° bin, giving each cell equal weight. For rose plot visualization, six consecutive 5° bins were summed into each of twelve 30° sectors. Sector radii were normalized to the largest sector fraction within each plot, setting the maximum radius to 1. The preferred-angle line indicated the resultant direction. Group vector strength was calculated from the mean angular profile and was distinguished from mean individual-cell vector strength.

### Convex hull occupancy maps

For spatial overlap maps, each convex hull was translated so that its soma center coincided with the center of a 512 × 512-pixel canvas. Hull coordinates were scaled uniformly so that the maximum distance from soma center to hull vertex equaled 200 pixels. Images were analyzed in their acquisition orientation without alignment to anatomical retinal landmarks. Angular coordinates and group occupancy maps were therefore expressed relative to image axes. Each transformed hull was rasterized as a filled binary mask with values of 255 inside the hull and 0 outside. Masks were stacked and averaged separately for each experimental group, giving each cell equal weight. The resulting 8-bit map approximated the fraction of normalized hulls covering each position on a 0–255 display scale.

These maps represented occupancy of the filled dendritic field envelopes, including spaces between processes enclosed by each hull. Maximum-radius normalization removed differences in absolute field size, which were assessed separately using calibrated hull area. The maps summarized relative hull geometry and overlap, rather than fluorescence intensity or the density of dendritic processes.

### Statistical analysis

The final dataset comprised cells from three different animals per group. For each group, convex hull areas were averaged within each animal. The resulting animal-level means were compared between control and Reln CKO using GraphPad Prism.

### Code availability

The custom ImageJ macros used for dendrite analysis, together with execution instructions, processing parameters, and examples of inputs and outputs were deposited to Zenodo.
